# Maptology: A Web-based tool that supports mapping tabular data to ontology terms

**DOI:** 10.64898/2026.12.14.772362

**Authors:** Gilyeon Hwang, Alyssa C. Parker, Moom R. Roosan, Michael R. Sayer, Stephen R. Piccolo

## Abstract

Sharing biological data publicly has become a norm. However, ensuring that humans and computers can interpret and reuse the data remains a challenge. When metadata are provided, different researchers often use different vocabulary to describe the same biological concepts. Annotating these metadata with standardized ontology terms provides a solution. Ontology terms are linked to formal definitions vetted through community review, which helps provide clarity, consistency, and a shared understanding across datasets. However, metadata annotation has traditionally required tedious and time-consuming efforts to match fields and values to appropriate ontology terms, often by searching, comparing, and validating each mapping manually. Existing software tools for facilitating this process are designed for mapping free text or lists of strings to ontology terms. However, researchers routinely store data in tabular form (e.g., as spreadsheets or delimited files); proper annotation requires mapping field names, field types, and categorical values to ontology terms. Doing so interactively could accelerate the process, support data-validation efforts, and enable greater customization. For example, it could enable mapping multiple terms to a single field or value when no single term is sufficiently descriptive. To address this need, we developed Maptology, an open-source Web application that enables researchers to upload tabular files, select ontologies to use for mapping, map fields and values to ontology terms, and export mappings in the community-supported LinkML and SSSOM formats. Maptology is available from https://github.com/gy-hwang97/Maptology.

## Background

Historically, biologists worked mostly independently of each other, and findings were communicated in relatively small circles, which led to disparate naming conventions for research variables and inconsistent coding of data values. Improved communication technologies, digitization of records, and policy changes have enabled more collaboration and data sharing among research groups^1,2^. In addition, biological data are now shared frequently in the public domain, with the goal of accelerating discovery^3–6^. However, differences in naming conventions and data values have persisted, making it difficult to infer semantic meaning from data, integrate disparate datasets, and reuse data more generally^7–12^. Individual researchers and standards bodies have recognized such problems and created ontologies and other controlled vocabularies; these specify standardized terms, synonyms, and relationships for scientific concepts^13^. Unfortunately, ontologies are not being used to annotate research data as universally as hoped^12,14,15^.

One particular need is to annotate biological data stored in tabular formats, including spreadsheets and delimited files (tab- or comma-separated). Such formats are widely used in biological research, where each row typically represents a biological sample (e.g., organism, specimen, or aliquot) and each column represents a measurement or characteristic of that sample^16^. Examples of such metadata include age, sex, body mass, height, reproductive status, genetic markers, behavior, diet, and habitat type. When such data are *not* mapped to ontology terms, researchers are left to guess the semantics of each column and data value. This is a major challenge for publicly available repositories; when researchers deposit data, they use a wide range of words and spellings to describe biological concepts^12^, and field names are often not descriptive^17^.

Even if column names are annotated with ontology terms, the values in those columns often are not. For categorical variables, researchers often use arbitrary values to represent a given concept. For example, to represent biological sex assigned at birth, one researcher might use “M” to represent *male*, “F” for *female*, and “NB” for *non-binary*; however, another researcher might spell out those words or use a numeric coding scheme. To further illustrate this challenge, we obtained drug-treatment data for 781 breast-cancer patients from an early version of The Cancer Genome Atlas^18^. A “pharmaceutical_therapy_drug_name” column had been assigned the Common Data Element (CDE) identifier “2975232”, which clarified that the data represented “individual agent(s) used as part of a prior treatment regimen”^19^. The CDE’s value domain allowed for a text-based description (no longer than 200 characters). After excluding values representing missingness (e.g., “[Not Available]” and “[Unknown]”) and values representing non-specific drug treatment terms (e.g., “chemo”, “NOS”, or “others”), 133 unique values remained (considering all spellings). In many cases, multiple names referred to the same drug, using either the drug’s generic name or a trade name. In one extreme example, 20 unique values referred to *cyclophosphamide*, an alkylating agent.

In a recent effort to map column names and values from breast-cancer datasets to ontology terms^20^, we found that a single term is often inadequate to represent a column’s semantics. For example, in a column named “micromet_detection_by_ihc”, unique values were “YES” and “NO”. In the National Cancer Institute Thesaurus (NCIT)^21^, we did not find a term representing the concept of detecting micrometases via immunohistochemical testing; however, we did find a term labeled “Micrometastasis Present Indicator (C202140)” and another labeled “Immunohistochemical Test (Code C51944).” In the same dataset, a categorical column had “peripheral blood leukocytes” as one of its unique values. In the absence of a single ontology term that represented this concept, we annotated these values with the “Peripheral Blood (C173496)” and “Leukocyte (C12529)” terms from NCIT. For columns with numeric data, it is inadequate to use a single ontology term (e.g., “Numeric Value (C81274)”) to represent data semantics. It is critical to clarify both the field’s biological concept (e.g., “Age at Diagnosis (C156420)” or “Tumor Size (C120284)”) and its units (e.g., “Year (Code C29848)” or “Millimeter (C28251)”).

An additional challenge is that in many cases, a single *ontology* is inadequate to describe all of the fields and values in a given dataset. Therefore, it may be essential for users to annotate a dataset using terms from multiple ontologies.

When researchers do annotate tabular files, a common practice is to store the annotations in a *data dictionary*. Often stored in spreadsheets—using arbitrary formats—data dictionaries typically specify the basic data type and a free-form description for each column. In lieu of a description, they may include mappings between columns and ontology terms, but providing mappings for categorical values is uncommon.

To an extent, BioPortal addresses the problems mentioned above. It serves as a public repository for more than 1,000 ontologies spanning diverse biology subdisciplines^22^. BioPortal provides basic functionality for finding and navigating ontologies, annotating free-form text, and understanding relationships among ontologies. However, it is not explicitly designed for annotating tabular data. Similarly, Zooma^23^, SORTA^24^, cTAKES^25^, MetaMap^26^, and *text2term*^27^ provide user interfaces that interactively suggest vocabulary terms for arbitrary text strings but not necessarily for tabular data. Manually copying information between tabular data files, these tools, and a data dictionary would be tedious and time consuming. *text2term* provides an ability to complete such tasks via an application programming interface, but many domain experts do not have programming expertise, and it would still require extensive back-and-forth steps to review suggested annotations and create the data dictionary.

To address these gaps, we developed Maptology, an interactive web application that enables biologists to annotate data stored in tabular formats. Maptology’s interactive nature enables researchers to create data schemas using their domain expertise and intuition—without computer programming. It requires the user to specify the basic data type for a column and then dynamically determines which types of annotations are appropriate. Users can assign multiple ontology terms per column (or categorical data value, where applicable); these terms can come from multiple ontologies. When users are determining which ontology terms to assign, Maptology suggests candidate terms, but it also provides a way to manually search for terms. After completing mappings, users can export the annotations as a data dictionary in the LinkML^28^ and SSSOM formats^29^, which are community standards and interpretable by humans and computers.

## Methods

Maptology is implemented using the Python programming language (https://python.org) and Streamlit framework (version 1.52 or higher)^30^. It is packaged as a software container, which can be run with minimal configuration and a single command on all major operating systems.

When Maptology is started, an API key for BioPortal must be specified. These can be requested from the BioPortal website. If configured to do so, Maptology can pull all available ontology files from BioPortal via its API^31^. Alternatively, the user can download individual ontology files via the user interface. BioPortal ontologies that include an OWL or OBO file can be downloaded. After each successful download, Maptology builds a local *term frequency-inverse document frequency* (TF-IDF) search index (cache) for that ontology.

Users begin by uploading a tabular data file in comma-separated value (CSV), tab-separated value (TSV), or Microsoft Excel (.xls or .xlsx extension) format. Column names in the file must be unique. Maptology stores the file in session memory; it does not write them to disk. A preview of the uploaded file is displayed to the user.

After selecting one or more ontologies, a dropdown with column names is presented to the user. Upon selecting a column, Maptology infers the basic data type of that column (e.g., String, Float, Date). If desired, the user can choose a different data type, unless that would conflict with the data (e.g., specifying Float for a column that contains non-numeric values). Based on a column’s basic data type, the application’s behavior changes slightly. If a column contains string or Boolean values, a summary of the column’s unique values is displayed. If a column is numeric or has dates and/or times, the value range is displayed. Additionally, Maptology searches the selected ontologies for term(s) that best match the column name. In doing so, it uses a TF-IDF methodology^32^. The user can choose any of the suggested terms. Alternatively, they can use keywords to search for other terms.

For string-based columns, users can map ontology terms to each unique data value. Again, candidate terms are suggested based on TF-IDF, and the user can search for alternatives.

As term mappings are specified, the user interface displays these mappings for the user’s review. When the user has completed this process, they can export the mappings in multiple formats. A simple CSV format is provided, along with the LinkML, SSSOM, and JavaScript Object Notation (JSON) formats^33^. In all cases, uniform resource identifiers associated with selected ontology terms are provided, along with the schema.org data type for each column. This information supports data documentation and provenance but also provides opportunities for subsequent research efforts, such as developing smarter auto-matching suggestions. Data schemas downloaded in the LinkML or SSSOM files can later be imported into Maptology for viewing and editing.

Maptology’s source code is available at https://github.com/gy-hwang97/Maptology and is shared under the Apache License 2.0 license. A demonstration version of the tool is available from https://bioapps.byu.edu/Maptology.

## Results

Maptology’s primary use case is to map individual column names or string values against selected ontologies. Thus, to support high responsiveness for these searches, we sought to maximize speed. Initially, we tried *text2term* using its TF-IDF mapping strategy, which their benchmarks revealed to be more accurate than other approaches^27^. However, even with its caching capability enabled, interactive searches lacked responsiveness for our use case. Therefore, we implemented alternative strategies, based on TF-IDF and inspired by the winning solution to the Metadata Automation DREAM Challenge^34^.

To assess accuracy and speed, we used three evaluation sets that were previously prepared by the *text2term* team: UK Biobank–EFO (UKBB), Biomappings, and OLS–EFO^35–37^. We followed the selection rules in the *text2term* evaluation code. For UKBB, we retained 899 of 1,565 rows with exact mappings and without a comma or || in the mapping field. For Biomappings, we kept 796 of 10,431 rows that mapped to EFO with “skos:exactMatch”. For OLS-EFO, we kept 9,998 of 35,028 rows that had a search label. We used the same selected rows when evaluating Maptology and *text2term*.

We tested six methods. Method A compares the query string with each term from the Experimental Factor Ontology (version 3.62.0); it treats each term’s preferred name and synonyms as one combined text. B2 uses the same approach but prioritizes exact matches for the preferred name or a synonym. E1 builds on B2 by searching each preferred name and synonym on its own instead of combining them. E2 builds on B2 by matching 3-grams rather than whole words, still using the combined name-and-synonym text. E12 combines E1 and E2: it searches each preferred name and synonym separately using 3-grams and keeps B2’s exact-match priority. For E2 and E12, the similarity is a TF-IDF cosine score over all of the 3-grams in a text; E12 keeps the highest of those scores among a term’s preferred name and synonyms. T uses text2term (version 4.5.0) with its TF-IDF mapper and no minimum similarity cutoff (min_score=0.0), so weaker matches can appear among the top five suggestions; we used text2term’s caching mechanism. We directed each method to return up to five suggestions. If the correct term was not in this set, it was counted as a miss.

Our E12 strategy performed better than our other methods and similarly to *text2term* in terms of accuracy (Figure 1). However, its speed was dramatically faster than *text2term* (Figure 2). Therefore, the Maptology application uses the E12 method. Because indices of all ontology terms and synonyms (where applicable) must be stored in memory, E12 accepts higher memory usage as a tradeoff for speed. However, Maptology users can map to a maximum of 10 ontologies, and a loaded index is shared by every session in the same server process, so we view this tradeoff as acceptable.

**Figure 1:**
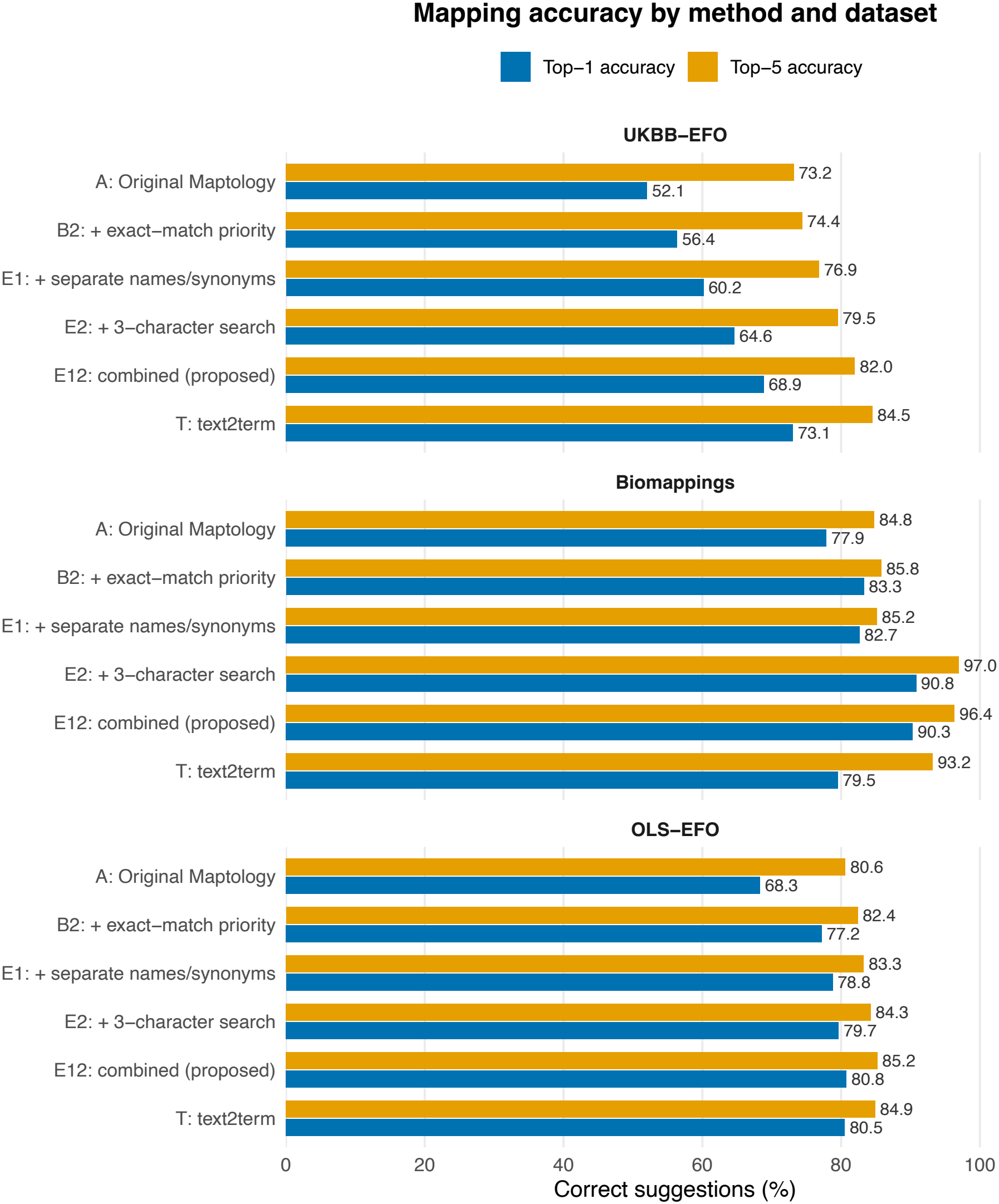
Mapping accuracy by method and dataset. Horizontal bars illustrate how often each method suggested the correct ontology term as its top match (Top-1) or among its top five matches (Top-5). Higher values indicate better performance. Results are shown separately for each evaluation set.

**Figure 2:**
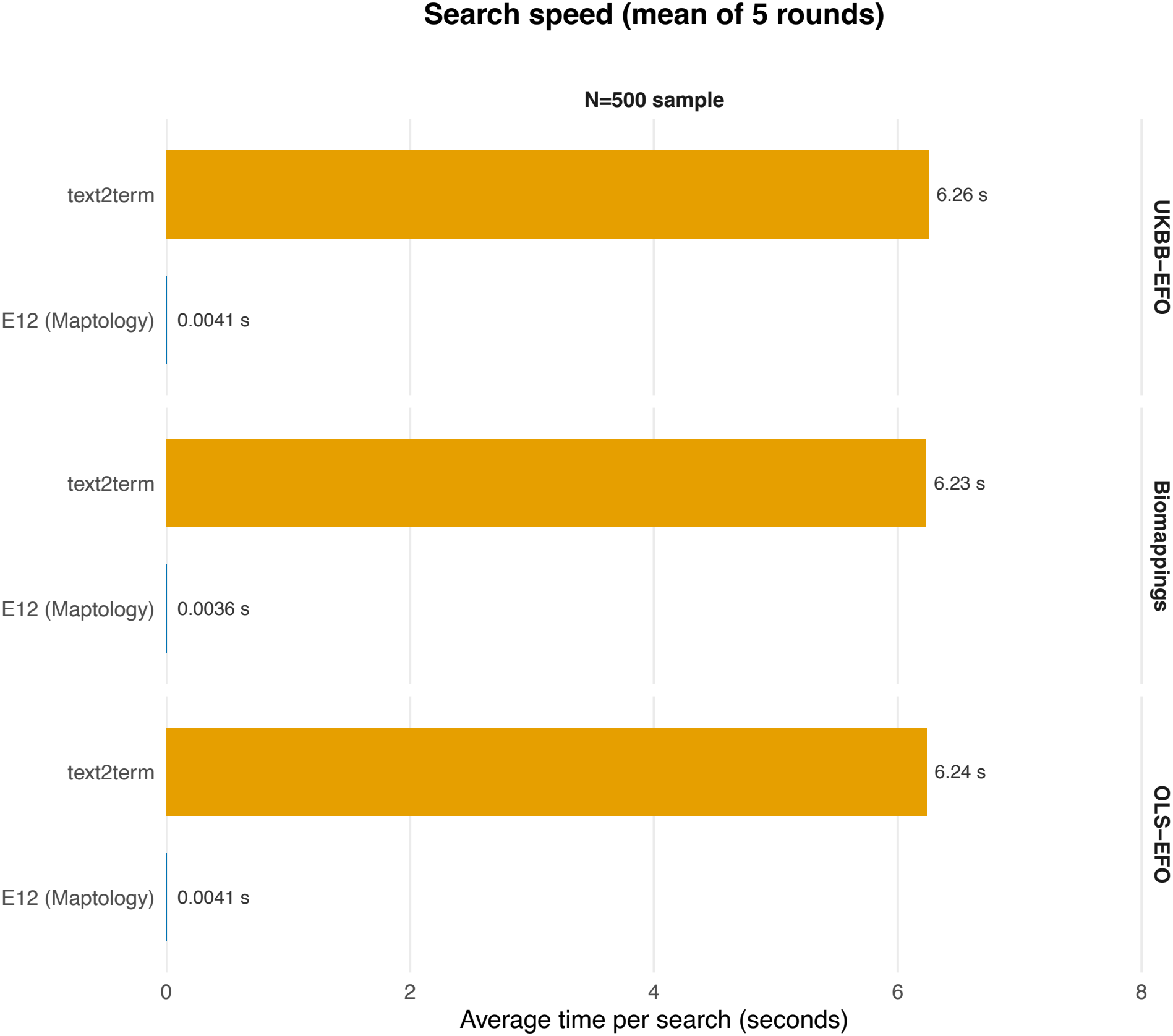
Speed comparison for Maptology E12 and text2term. Horizontal bars show the mean time per search, in seconds, across five measured rounds. We compared Maptology’s E12 method against text2term, using the same 500 randomly chosen search strings for each dataset. Each panel represents one evaluation set. For each combination of method, dataset, and round, a fresh process first loaded the information needed for searching and then timed searches one string at a time. That preparatory loading was not included in the timed measurements. Each timed measurement covered looking up one string and producing its suggested matches. Lower values indicate faster searches.

The E12 approach uses scikit-learn’s TfidfVectorizer class^38^ to calculate TF-IDF matrices based on 3-grams of ontology term names and synonyms (when available). During index construction, E12 converts ontology term names and synonyms into TF-IDF feature vectors; the resulting sparse matrix is stored using SciPy^39^, the fitted vectorizer is serialized using Python’s pickle package, and the exact-match lookup is written with *ormsgpack* (with NumPy used for compact alias-to-concept arrays)^40,41^. At search time, these artifacts are loaded into memory once per ontology, the query string is transformed with the saved vectorizer, and candidate terms are ranked by sparse vector similarity, computed with scikit-learn/SciPy routines. Ranked candidates are assembled into tables with pandas^42^ for display and user review.

## Additional declarations

This work was supported by the National Institutes of Health [grant number 5R03HL168983]. After writing code manually, we used the Cursor integrated development environment and the Grok 4.7, Claude Opus 4.5, Claude Opus 5, and Claude Opus 5.5 models. We used these to improve algorithmic efficiency, fix bugs with session-state handling, improve user-interface performance and usability, and draft portions of the benchmarking scripts. We iteratively provided prompts and evaluated generated code and the app’s behavior resulting from generated code.

